# An ultradian two-process model with a post-wake refractory period predicts REM sleep onset

**DOI:** 10.64898/2026.12.12.773513

**Authors:** Shuzo Sakata, Mirna Merkler

## Abstract

In mammals, sleep alternates between non-rapid eye movement (NREM) and REM sleep in ultradian cycles, yet the mechanisms governing the NREM-to-REM transition remain unclear. Two mechanisms have been proposed: a homeostatic “hourglass”, in which pressure for REM builds during NREM, and an infraslow (∼0.02 Hz) rhythm in sigma-band EEG power that gates this transition. Here we propose an ultradian two-process model that unifies these mechanisms: the moment-to-moment probability of entering REM is the product of REM pressure (Process R) and a gate set by the phase of the infraslow rhythm (Process I). Analyzing mouse sleep recordings, we found that each process improved the prediction of REM onset, and together they outperformed either alone, whereas including their interaction yielded no further improvement. We replicated these findings in a publicly available multi-laboratory cohort. We also identified a post-wake refractory period for REM onsets; incorporating this constraint further improved model prediction. Thus, REM pressure and infraslow phase jointly predict REM sleep onset with a post-wake refractory period.

## Introduction

Sleep is a fundamental state observed across the animal kingdom (Cirelli & Tononi, 2008; Allada & Siegel, 2008; Joiner, 2016; Keene & Duboue, 2018; Anafi et al., 2019). Across the daily timescale, sleep timing is governed by two major processes: a homeostatic sleep process that builds with waking and dissipates with sleep (Process S), combined with a circadian process that is independent of sleep history (Process C) (Borbély, 1982; Daan et al., 1984; Borbély et al., 2016). In this two-process model, the two terms are separately identifiable, allowing each to be measured, manipulated and predicted. Within mammalian sleep, brain states also alternate between non-rapid eye movement (NREM) and rapid eye movement (REM) sleep (Aserinsky & Kleitman, 1953; Dement & Kleitman, 1957). This ultradian cycle between NREM and REM sleep has been modeled as the output of interacting REM-on and REM-off populations, from reciprocal-interaction and limit-cycle formulations (McCarley & Hobson, 1975; Hobson et al., 1975; Massaquoi & McCarley, 1992) to network models of the sleep–wake cycle (Weber, 2017; Héricé et al., 2019; Héricé & Sakata, 2019). However, these models generate the cycle rather than decompose the timing of a given transition into separately measurable contributions.

Over the past three decades, two distinct processes influencing the timing of REM onset have been characterized largely in isolation. The first process is homeostatic: REM propensity accumulates during NREM (Benington & Heller, 1994; Benington et al., 1994; Franken, 2002; Weber et al., 2018) and is discharged by REM itself, so that a longer REM episode is followed by a longer interval before the next (Ocampo-Garcés & Vivaldi, 2002; Weber et al., 2018; Park et al., 2021). Evidence of this homeostatic “hourglass” mechanism has also been observed in humans (Barbato & Wehr, 1998; Park & Weber, 2020; Cajochen et al., 2024; Akhavan et al., 2026).

The second process is rhythmic: sigma-band (10–15 Hz) power during NREM fluctuates at an infraslow frequency (∼0.02 Hz), organizing NREM into alternating periods of continuity and fragility (Lecci et al., 2017; Cardis et al., 2021; Fernandez & Lüthi, 2020). These oscillations are inversely correlated with locus coeruleus noradrenergic activity (Osorio-Forero et al., 2021; Kjaerby et al., 2022). Consequently, locus coeruleus dynamics gate the NREM–REM transition, restricting REM entry to a preferred phase (Osorio-Forero et al., 2025) alongside characteristic shifts in spindle activity (Bandarabadi et al., 2020).

Despite these advances, how these two processes combine at the moment of the NREM-to-REM transition remains to be established. Here we propose an ultradian two-process model in which the moment-to-moment probability of entering REM is the product of a REM-pressure hourglass (Process R) and a gate set by the phase of the infraslow sigma rhythm (Process I). We first develop the model in an in-house mouse cohort (Merkler et al., 2026) and subsequently validate it in a large, publicly available multi-laboratory cohort. Furthermore, we examine how intermittent waking affects transition timing. We find that each process improves REM onset prediction beyond the other, with no interaction detected between them. Finally, incorporating a post-wake refractory period for REM onset further improves model performance.

## Results

### An ultradian two-process model for the timing of REM sleep

To examine how REM pressure and the infraslow rhythm jointly govern the timing of REM sleep, we modeled the NREM-to-REM transition rate as a multiplicative hazard function (**Fig. 1a**; Methods). The hazard represents the instantaneous probability of entering REM and is defined as the product of a baseline transition rate and multiplicative factors for each contributing process. The first factor is a slow REM-pressure hourglass, Process R (“R” denoting REM), which accumulates with cumulative NREM duration since the last REM episode and dissipates during each REM episode. Process R therefore determines the baseline likelihood of REM onset across the timescale of minutes. The second factor, Process I, acts as a gate: a multiplier that oscillates with the phase (i.e., position within each cycle) of the infraslow rhythm in sigma-band (sleep spindle) electroencephalogram (EEG) power. Within the permissive window opened by REM pressure, Process I modulates the precise timing of REM onset. Because these factors act multiplicatively on the hazard, each exerts the same relative effect regardless of the value of the other: for example, if a favorable infraslow phase doubles the hazard, it does so equally at low and at high pressure. Multiplicative scaling is distinct from a statistical interaction, in which the effect size of one factor depends on the level of the other (e.g., a gate whose modulation depth increases as REM pressure builds).

**Fig. 1.**
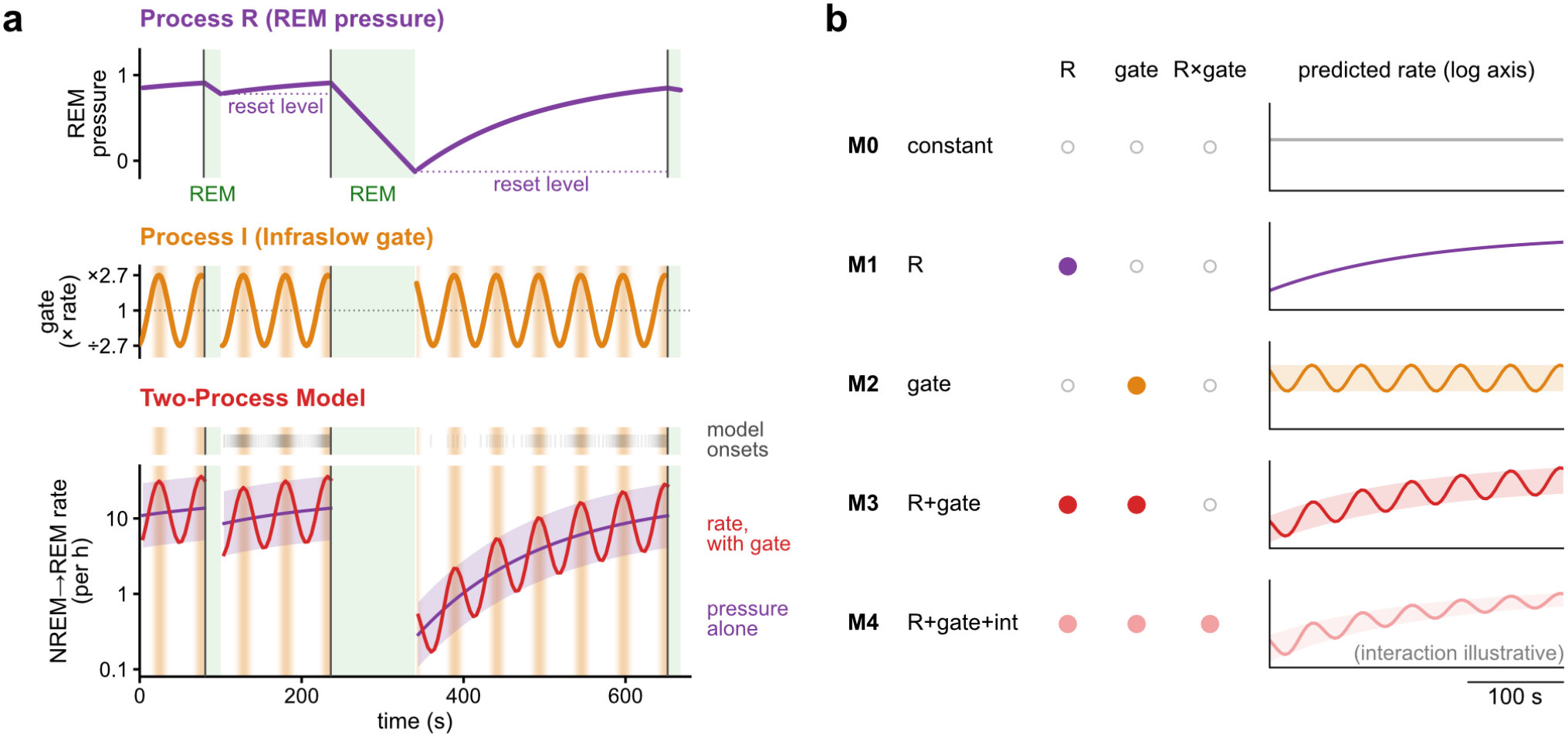
Ultradian two-process model. **a**, An illustration of the model dynamics. Top, REM pressure (Process R) accumulates during NREM sleep and dissipates during each REM episode (green shading), with greater discharge following longer episodes. Middle, the infraslow gate (Process I), showing the multiplicative factor applied by the infraslow sigma rhythm to the NREM-to-REM transition rate during NREM sleep. Bottom, the two-process model: the rate from pressure alone (purple; band, the gate’s range) and its product with the gate (red); gray ticks, simulated REM onsets. **b**, The five candidate models evaluated throughout the study, summarized by their constituent terms (filled circles) and predicted transition rates during a long NREM episode (logarithmic scale): M0, constant rate; M1, Process R alone; M2, Process I alone; M3, both processes; and M4, both processes and their interaction. Colors correspond to the underlying process in each model.

We evaluated five nested variants of this ultradian two-process model (**Fig. 1b**): a constant hazard (M0), Process R alone (M1), Process I alone (M2), both processes combined multiplicatively (M3), and both processes plus their interaction (M4), in which the gate’s depth and preferred phase vary with REM pressure. Comparing M3 against M1 and M2 tests whether each process contributes unique predictive value beyond the other, and comparing M4 against M3 tests for an interaction between the two processes.

### Both processes are present in the in-house cohort

To examine whether both processes are present in our dataset, we analyzed an in-house cohort of 22 mice (Merkler et al., 2026). A sleep cycle was defined as the interval from the end of one REM episode to the start of the next. We analyzed cycles that contained at least 20 s of NREM sleep and were not interrupted by a wake bout of 2 min or more (Methods). Of the 22 mice, 19 had at least one such cycle (141 cycles in total), whereas in the remaining 3, every cycle contained a longer wake bout.

As reported previously (Merkler et al., 2026), a longer REM episode was followed by more NREM sleep before the next (Spearman’s ρ = 0.55, 95% confidence interval 0.34 to 0.70, 141 cycles; **Fig. 2a**), consistent with a homeostatic hourglass mechanism.

**Fig. 2.**
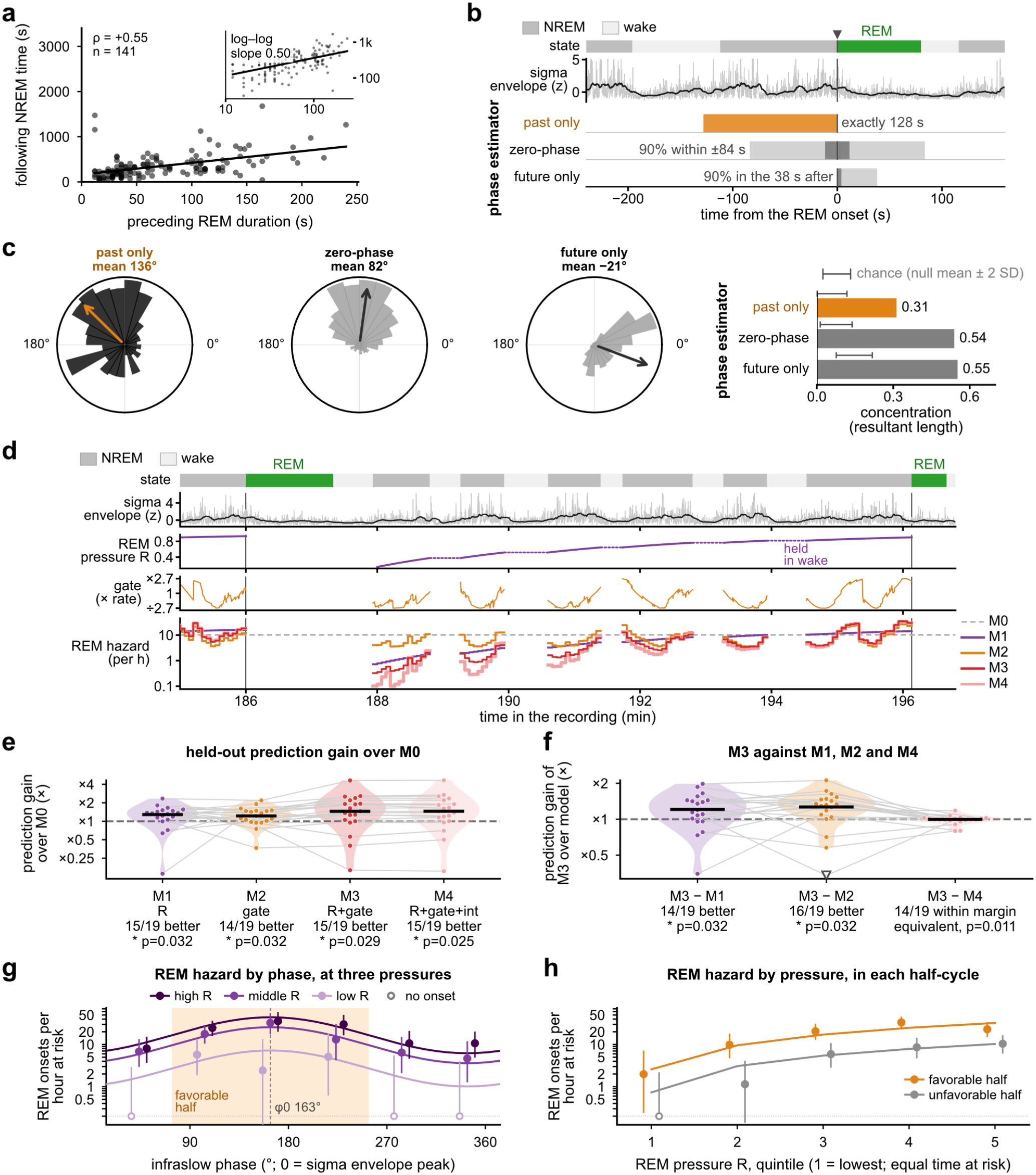
In the in-house cohort, REM pressure and infraslow phase jointly predict REM onset without detectable interaction. **a**, REM episode duration against subsequent NREM duration (ρ, Spearman’s rank correlation); line, least-squares fit; inset, same data on log–log axes. **b**, Example window illustrating the temporal support of each phase estimator at a single REM onset (orange, past-only; dark and light shading, 50% and 90% of estimator weight). **c**, REM onset phase (402 REM onsets, 22 mice) estimated by each method (0°, sigma-envelope peak; arrows, mean phase direction). Right, phase concentration (resultant length); whiskers, shifted-timing null (mean ± 2 s.d.). **d**, Example recording showing Process R (dotted during waking), the infraslow gate and the REM hazard predicted by each model (M0 dashed). **e**, Held-out prediction gain of each model over M0 across individual mice; numbers indicate mice improved. **f**, Prediction gain of M3 over M1 (adding the gate), M2 (adding Process R) and M4, colored as in e; for M4, the number indicates mice within the equivalence margin. **g**, Empirical REM hazard across infraslow phase (60° bins; orange shading, favorable half-cycle centered on the gate’s fitted peak *φ*_0_) stratified by tertiles of Process R; open circles, bins with no onsets. **h**, Empirical hazard across quintiles of Process R in each half-cycle. Panels e–h, 19 mice and 141 analyzed cycles. Statistics: one-sided Wilcoxon signed-rank tests, p Holm-adjusted across eight comparisons (*p < 0.05); “equivalent”, two one-sided tests (TOST); horizontal bars, Hodges–Lehmann medians; open triangles, points off scale; g, h, exact Poisson 95% confidence intervals.

To test the gate, we needed to estimate the phase of the infraslow rhythm at each REM onset without contamination from post-onset signals. A conventional zero-phase band-pass filter draws samples from up to a minute or more on both sides of each time point (**Fig. 2b**); consequently, the abrupt drop in sigma power at REM onset biases the phase assigned to the transition. We therefore estimated the infraslow phase of the sigma-band envelope from the preceding 128 s using causal windowed harmonic regression (Methods), and compared this past-only phase with both the zero-phase filter and a control estimator that samples only the future (**Fig. 2b,c**).

Because a phase can be estimated at any REM onset, this comparison included all 402 REM onsets across the 22 mice, whether or not they ended an analyzed cycle (**Fig. 2c**). The past-only phase clustered around 136°, on the falling limb of the sigma envelope (where 0° represents the peak and 180° the trough), with a resultant length of 0.31 (a measure of phase concentration from 0, no preferred phase, to 1, a single phase). By contrast, the zero-phase estimate was more concentrated (0.54) but shifted to a different phase (82°; see also Merkler et al., 2026), while the future-only estimate was similarly concentrated (0.55) at −21°. A phase computed from both sides of the onset therefore conflates pre-transition dynamics with post-transition changes. These results demonstrate that REM sleep behaves as if it discharges a homeostatic pressure that accumulates during NREM sleep, and REM onsets cluster at an infraslow phase that is identifiable before the transition. All subsequent models use this past-only phase estimate.

### REM pressure and infraslow phase together predict REM onset

To determine whether the two processes together predict REM onset better than either alone, we fitted the five candidate models (**Fig. 1b**) to the in-house cohort and evaluated each model on held-out mice by leave-one-mouse-out cross-validation (Methods). Model performance was quantified as the held-out log-likelihood (the log of the probability that a model, fitted without a given mouse, assigns to the observed timing of that mouse’s REM onsets), and each improvement was expressed as a prediction gain: the geometric mean, across onsets, of how many times more probable one model makes the observed onset timing than another.

**Figure 2d** illustrates the REM hazard predicted by each model across a segment of one recording, from a long (80 s) REM episode to the next. Following the long episode, Process R alone (M1) produces a REM hazard that starts low and rises steadily across the cycle, whereas Process I alone (M2) generates a hazard that oscillates with the infraslow rhythm. The two-process model (M3) combines both components, and adding their interaction (M4) alters the trajectory little except at low pressure early in the cycle. Notably, REM onsets occur at varied phases, as expected of a gate that modulates transition probability rather than deterministically triggering an event.

To assess model performance quantitatively, we first compared the prediction gain of each model against M0, a constant hazard (**Fig. 2e**). Every model outperformed M0: M1 in 15 of 19 mice (p = 0.032; gain 1.21), M2 in 14 (p = 0.032; gain 1.21), M3 in 15 (p = 0.029; gain 1.45) and M4 in 15 (p = 0.025; gain 1.44; Holm-adjusted across eight comparisons), indicating that each process contributes to onset prediction. Because M3 and M4 achieved the largest gains, we next compared M3 against the other models (**Fig. 2f**). Adding the gate to Process R improved prediction (14 of 19 mice, p = 0.032; gain 1.20), as did adding Process R to the gate (16 of 19, p = 0.032; gain 1.20). However, adding the interaction term yielded no further improvement (11 of 19 mice, p = 0.445; gain 0.99), and M4 was equivalent to M3 within the equivalence margin (p = 0.011).

Because the two processes combine multiplicatively in M3, the model predicts that REM onsets should be more frequent in the favorable half of the infraslow cycle at every level of REM pressure, and more frequent at higher pressure across phases. To test this prediction, we estimated the REM hazard empirically in two ways, after stratifying the NREM time between REM episodes by REM pressure (**Fig. 2g,h**). Plotting the REM hazard against infraslow phase across three REM pressure tertiles (low, middle and high) showed that the hazard was higher within 90° of the gate’s fitted peak (*φ*_0_ = 163°) at every level, with higher pressure shifting the entire curve upward (**Fig. 2g**). Similarly, plotting the REM hazard against five REM pressure quintiles within each half-cycle (**Fig. 2h**) showed that the hazard rose with pressure in both halves, with the favorable half remaining above the unfavorable half at all five levels. These empirical patterns are consistent with the model’s predictions. Collectively, these results indicate that REM pressure and infraslow phase each convey unique predictive information about REM onset timing.

### Both processes also predict REM onset in a multi-laboratory cohort

To assess whether these findings generalize beyond a single small cohort, we evaluated the model in a larger, publicly available dataset comprising 89 freely moving mice from 5 laboratories (6 to 32 mice per laboratory) and 4,325 analyzed cycles (Methods). Both the hourglass relation (ρ = 0.58; **Fig. 3a**) and the clustering of REM onsets by infraslow phase (resultant length 0.17 across 5,612 onsets in 92 mice; **Fig. 3b**) were replicated in this cohort.

**Fig. 3.**
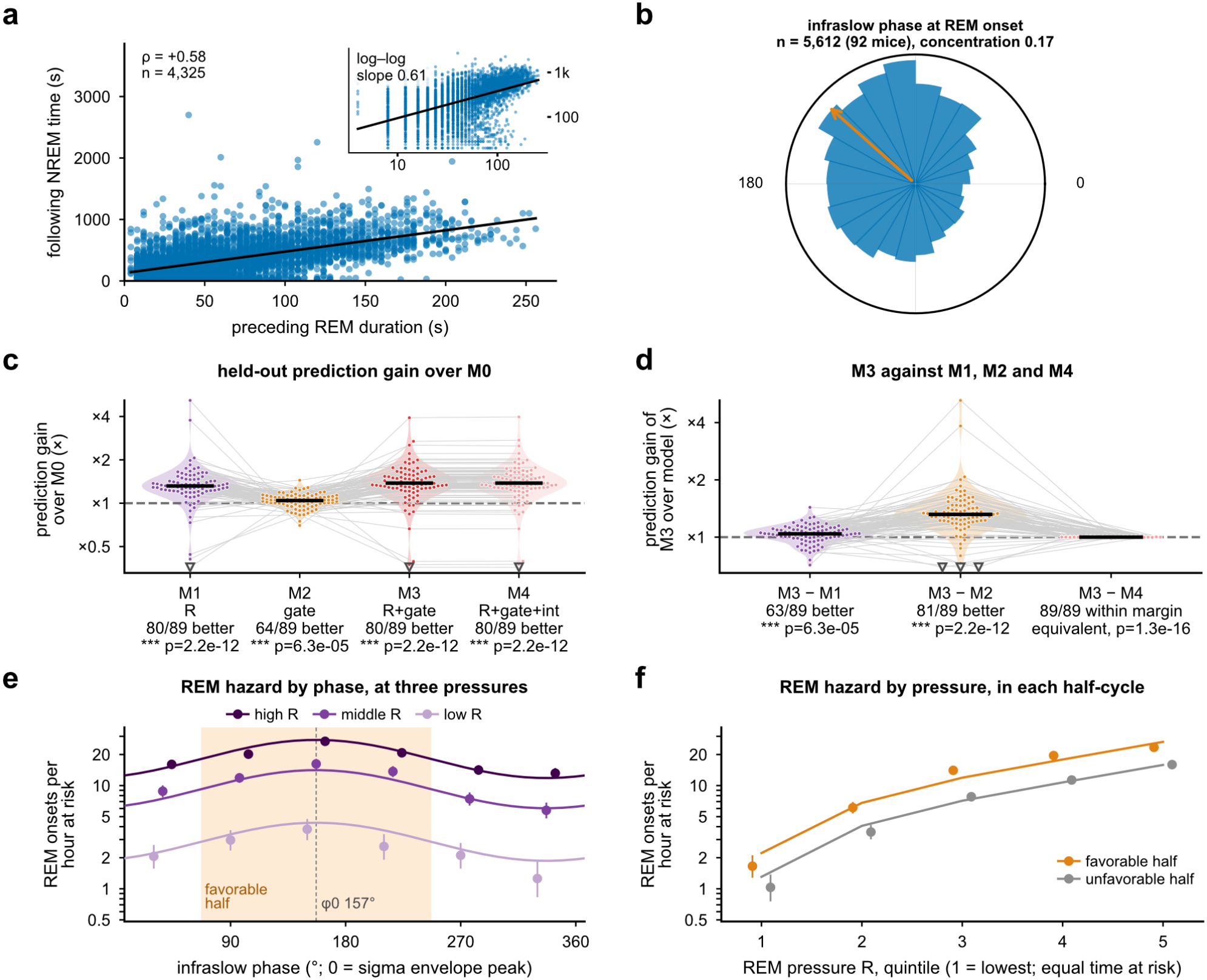
In a multi-laboratory cohort, both processes again predict REM onset without detectable interaction. Data from 89 freely moving mice across 5 laboratories (4,325 analyzed cycles), pooled across laboratories (individual laboratories in Supplementary Fig. 1). **a**, REM episode duration against subsequent NREM duration (ρ = 0.58). **b**, Past-only infraslow phase at REM onsets entered from NREM sleep in 92 mice, excluding the first 300 s of each recording (5,612 onsets). **c**, Held-out prediction gain of each model over M0, one dot per mouse. **d**, Prediction gain of M3 over M1, M2 and M4; for M4, the number indicates mice within the equivalence margin. **e**, Empirical REM hazard across infraslow phase at low, middle and high REM pressure (tertiles of Process R). **f**, Empirical hazard across REM pressure (quintiles) in the favorable and unfavorable half-cycles; lines show M3 predictions (the empirical hazard rises more steeply with pressure than M3 predicts). Statistics as in Fig. 2: the printed p values are Holm-adjusted across eight post hoc comparisons (***p < 0.001).

Consistent with the in-house cohort, every model outperformed M0 (**Fig. 3c**): M1 in 80 of 89 mice (p = 2e-12; gain 1.28), M2 in 64 (p = 6e-5; gain 1.04), M3 in 80 (p = 2e-12; gain 1.33) and M4 in 80 (p = 2e-12; gain 1.33; Holm-adjusted). The two processes again provided complementary predictive value (**Fig. 3d**): adding the gate to Process R improved prediction in 63 of 89 mice (p = 6e-5; gain 1.04), and adding Process R to the gate improved prediction in 81 of 89 mice (p = 2e-12; gain 1.28). By contrast, adding their interaction yielded no improvement (44 of 89 mice, p = 0.540; gain 1.00), with all 89 mice falling within a narrow equivalence margin of M3 (p = 1e-16).

Empirical hazard estimates were again consistent with a multiplicative combination of the two processes (**Fig. 3e,f**): the hazard was 7.5-fold higher in the highest tertile of REM pressure than in the lowest (95% confidence interval 6.5–8.7) and 1.65-fold higher in the favorable half-cycle than in the unfavorable half-cycle (95% confidence interval 1.49–1.84).

Because these analyses pooled data across five laboratories, we also evaluated each laboratory separately (**Supplementary Fig. 1**). The hourglass relation held in every laboratory (ρ = 0.52 to 0.62; **Supplementary Fig. 1a**), and REM onsets clustered by infraslow phase in every laboratory (resultant length 0.17 to 0.35), although the mean onset phase varied across laboratories (43° to 181°; **Supplementary Fig. 1b**). Process R improved prediction in the majority of mice in every laboratory, and the infraslow gate did so in the majority of mice in 4 of the 5 laboratories (**Supplementary Fig. 1d**). Thus, across mouse cohorts, REM pressure and infraslow phase each improved the prediction of REM onset, and no interaction between them was detected.

### A post-wake refractory period further improves REM onset prediction

So far, the model has not accounted for how waking affects REM onset timing. Because REM sleep is almost never entered directly from waking (51 of 7,002 REM onsets in the multi-laboratory cohort and none in the in-house cohort), we reasoned that REM propensity may be transiently suppressed after each wake bout: a refractory period, analogous to that observed after REM episodes in long sleep cycles (Park et al., 2021). **Figure 4a** illustrates how such a refractory period would shape the REM onset hazard. In the base model, Process R maintains REM pressure across a wake bout, neither advancing nor resetting it, so the predicted REM hazard can remain high immediately upon resuming NREM sleep. By contrast, a post-wake refractory period would suppress the REM hazard immediately after a wake bout.

**Fig. 4.**
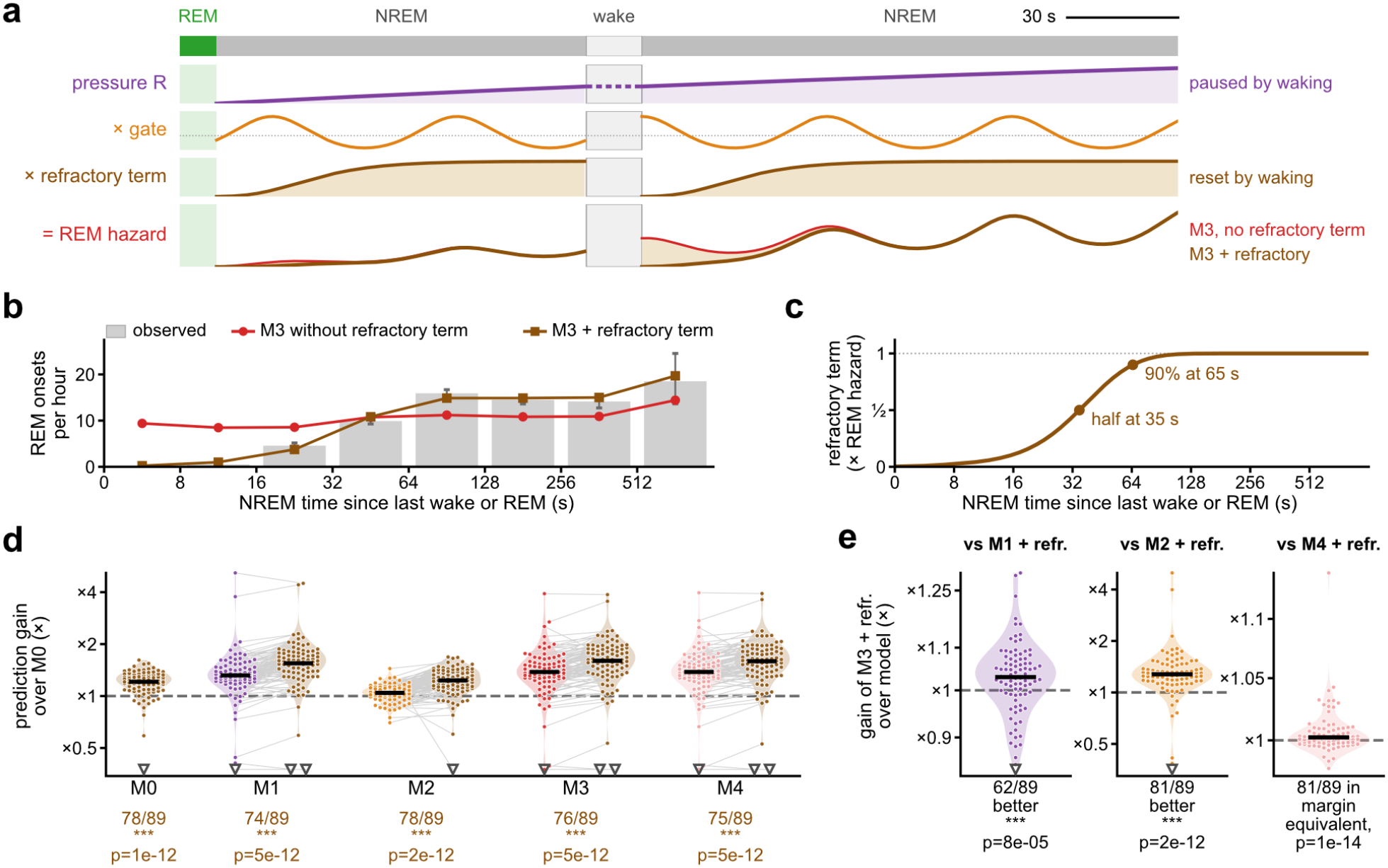
A post-wake refractory period improves the prediction of REM onset. Data from the multi-laboratory cohort (89 mice, 4,325 analyzed cycles). **a**, Schematic of the model components: REM pressure (purple) pauses during a wake bout, the infraslow gate (orange) tracks the infraslow phase, and the refractory term (brown) suppresses the hazard after each wake bout; bottom, combined REM hazard without (red, M3) and with (brown) the refractory term. **b**, Empirical REM onsets per hour of NREM at risk against NREM time since the last wake bout or REM episode (bars, exact Poisson 95% confidence intervals), with M3 predictions without (red) and with (brown) the refractory term; the x axis is linear to 8 s, then logarithmic in doubling bins. **c**, Fitted refractory term (hazard multiplier as a function of NREM time). **d**, Held-out prediction gain over M0 per mouse for M0–M4 without and with (brown) the refractory term; values below each model give the mice improved by the term and p, Holm-adjusted across six post hoc comparisons (the five shown and both processes added to the refractory term alone). **e**, Prediction gain of M3 with the refractory term over M1 (adding the gate), M2 (adding pressure) and M4, each including the refractory term, colored as in d and plotted on its own y-axis scale; p for M1 and M2, Holm-adjusted across these two comparisons; for M4, the number indicates mice within the equivalence margin. Statistics: one-sided Wilcoxon signed-rank tests on per-mouse totals (***p < 0.001); “equivalent”, two one-sided tests (TOST); horizontal bars, Hodges–Lehmann medians; open triangles, mice off scale.

To test this hypothesis, we examined the empirical REM onset rate after waking in the multi-laboratory cohort (**Fig. 4b**). Only 20 of 4,325 onsets occurred within the first 16 s of NREM after a wake bout or REM episode, whereas the two-process model (M3) predicted 569. To capture this suppression, we introduced a multiplicative refractory term that attenuates the hazard after each wake bout and recovers with subsequent NREM time (**Fig. 4a**), using a functional form fixed beforehand in the in-house cohort (Methods). In the multi-laboratory cohort, this term recovered halfway in 35 s and to 90% in 65 s (**Fig. 4c**). Because after REM, mice usually woke briefly before NREM sleep resumed (94% of multi-laboratory and 99% of in-house cycles), the refractory term almost always counted time from waking (more than 98% of the analyzed NREM time).

Adding this refractory term improved held-out prediction for every model (**Fig. 4b,d**), in 74 to 78 of 89 mice per model (prediction gains 1.16 to 1.23; Holm-adjusted, all p ≤ 5e-12). Largely consistent trends were observed in the in-house cohort (17 to 18 of 19 mice improved per model; **Supplementary Fig. 2**). With the refractory term included in every model, we again compared M3 with M1, M2 and M4 (**Fig. 4e**). Adding the gate improved prediction in 62 of 89 mice (p = 8e-5; gain 1.02) and adding Process R in 81 (p = 2e-12; gain 1.24), both Holm-adjusted across the two comparisons. As before, adding their interaction did not improve prediction, and 81 of 89 mice fell within the equivalence margin (p = 1e-14). Collectively, these results indicate that a refractory term spanning roughly the first half-minute of NREM after waking improves the prediction of every model.

## Discussion

In the present study, we developed an ultradian two-process model of REM sleep onset. In both an in-house cohort and a large, publicly available multi-laboratory cohort of mice, the timing of REM onset was predicted by two processes, each multiplicatively scaling the instantaneous probability of entering REM. REM pressure (Process R) accumulates during NREM sleep and dissipates during REM, setting the baseline REM propensity over a timescale of minutes. A gate set by the phase of the infraslow sigma rhythm (Process I) modulates the precise timing of REM onset within each cycle of about a minute. Each process improved the held-out prediction of REM onset, whereas their interaction did not, indicating that the gate’s effect did not detectably depend on REM pressure. Finally, adding a post-wake refractory period further improved the prediction.

Our framework is an ultradian counterpart of the daily two-process model (Borbély, 1982; Daan et al., 1984), which combines a homeostatic process that accumulates during waking with a circadian oscillation. In our model, REM pressure (Process R) that accumulates during NREM is combined with an infraslow oscillation (Process I) estimated from each recording rather than imposed as a fixed sinusoid. The model terms operate on multiple timescales: REM pressure modulates the hazard over minutes, the infraslow phase within a cycle of about a minute, and the refractory period over the first half-minute after an arousal. Previous work modeled REM pressure as a propensity estimated from sleep history (Park et al., 2021), characterized the infraslow rhythm of NREM sleep (Lecci et al., 2017; Osorio-Forero et al., 2021) and its gating of REM entry at a preferred phase (Osorio-Forero et al., 2025), and forecast REM onset from heart rate, the EEG and sleep history (Leguia et al., 2025; Hao et al., 2026). To our knowledge, no previous model has unified these processes in a single formulation. By placing REM pressure, the infraslow gate and a post-wake refractory period in one instantaneous hazard, our framework allows the contribution of each term, and any interaction between them, to be tested in held-out animals.

We also showed that estimating the infraslow phase at an NREM-to-REM transition requires care (**Fig. 2b,c**): a conventional zero-phase filter assigns each time point a phase partly determined by the signal after it, which at REM onset is the transition itself. The past-only phase estimate largely avoids this contamination. Nevertheless, we cannot rule out that human-scored transition boundaries carry a placement bias aligned with the rhythm.

We consistently observed that the two processes combined without a detectable interaction: adding an interaction term did not improve held-out prediction. Separable contributions to the hazard do not imply, however, that the underlying processes are mechanistically unrelated. In the multi-laboratory cohort, the empirical hazards in the two halves of the infraslow cycle converged more closely at the highest pressure than M3 predicts (**Fig. 3f**). Although not detected by the held-out interaction test, this convergence may reflect weak coupling between the two processes, a ceiling on the hazard at high pressure, or sampling variability.

What neural circuits could implement the two processes? REM pressure is thought to accumulate in REM-regulating circuits during NREM and to dissipate during REM (Weber et al., 2018; Park & Weber, 2020), and a distributed neural correlate has also been reported (Merkler et al., 2026). Meanwhile, the gate’s sigma rhythm co-fluctuates with infraslow oscillations in locus coeruleus activity and noradrenaline release, and low locus coeruleus activity is required for NREM-to-REM transitions (Osorio-Forero et al., 2021; Kjaerby et al., 2022; Osorio-Forero et al., 2025). The gate may therefore reflect the noradrenergic state of NREM sleep, with spindle activity, which rises before REM onset (Bandarabadi et al., 2020), as one of its cortical signatures. How these two circuit mechanisms jointly govern NREM-to-REM transitions remains to be elucidated.

What could mediate the post-wake refractory period? One candidate is the locus coeruleus. During NREM sleep, locus coeruleus activity oscillates on the infraslow timescale: high activity favors microarousals, whereas low activity favors REM entry (Osorio-Forero et al., 2025; Lüthi & Nedergaard, 2025). After an awakening, REM onset may therefore be delayed until locus coeruleus activity has subsided. A similar refractory period, accompanied by frequent microarousals, follows REM episodes in long sleep cycles (Park et al., 2021). The post-wake refractory period partly overlaps with the infraslow gate: adding it to the model reduced the gate’s incremental predictive gain. Part of what the gate captures may therefore reflect recovery from arousal. Because locus coeruleus activity was not recorded here, simultaneous recordings will be needed to test whether the refractory period lasts as long as locus coeruleus activity takes to decline after an awakening.

### Limitations of the study

Our study has three main limitations, each motivating future work. First, the model captures when REM begins rather than the underlying circuit mechanisms: it identifies two processes and a refractory period from the hypnogram and the EEG, but not the neurons or pathways that implement them. Recording or manipulating REM-regulating circuits and locus coeruleus activity as REM pressure builds would test whether each process maps onto the substrates proposed here.

Second, the model predicts REM onset but not REM offset. REM episode duration enters only retrospectively, through the pressure it discharges, leaving the exit from REM unmodeled. Because REM propensity at onset may itself influence episode duration (Akhavan et al., 2026), a hazard function for REM termination, with its own pressure and phase terms, would close the ultradian cycle and allow full sequences of NREM and REM sleep to be simulated and compared with recordings.

Third, both cohorts consisted of mice analyzed in 4 s epochs, and the refractory term was introduced post hoc, after the initial models had been compared. Whether the model generalizes to other species and to coarser scoring epochs in humans remains to be established.

### Conclusions

Just as the daily two-process model separated sleep homeostasis from circadian timing, the ultradian two-process model separates REM pressure from infraslow gating in the timing of each REM onset, with a refractory period after waking. Because each process enters as its own multiplicative factor, the model provides a quantitative baseline against which experimental manipulations or pathological disruptions can be benchmarked. Specifically, raising REM pressure should scale the REM hazard by the same factor at every infraslow phase, whereas shifting the infraslow rhythm should shift REM onsets correspondingly. More broadly, our model offers a framework for investigating how multi-timescale homeostatic and oscillatory processes combine to determine state transitions.

## Methods

### Animals and datasets

#### In-house cohort

All experimental procedures were described previously (Merkler et al., 2026). Briefly, procedures were approved by the University of Strathclyde Animal Welfare and Ethical Review Body and carried out under UK Home Office project licenses (PP0688944 and PP5504676) in accordance with the Animals (Scientific Procedures) Act 1986. Wild-type C57BL/6 mice of both sexes (10 females and 12 males, 9–28 weeks old) were housed on a 12/12 h light/dark cycle until surgery; sex was not analyzed as a biological variable. Mice were implanted with EEG screw electrodes over the frontal and parietal cortices and EMG wires in the neck muscles, habituated to head fixation, and recorded head-fixed during zeitgeber time 3–11, in sessions lasting up to 4 h on up to 4 days. Neuropixels probes were inserted acutely; only the EEG and EMG signals, acquired at 2.5 kHz and downsampled to 1 kHz, were analyzed here. Vigilance states were visually scored in 4 s epochs from the EEG and EMG by a single experimenter. Of the 22 recorded mice, the 19 with at least one analyzable sleep cycle (defined below) contributed 40 recordings.

#### Multi-laboratory cohort

The Mouse Sleep Staging Validation dataset (OpenNeuro ds006366) comprises EEG and EMG recordings from healthy, freely moving mice in five European laboratories, each recording scored by one expert, with scores provided in 4 s epochs (Rose et al., 2025). The infraslow phase at REM onset (**Fig. 3b** and **Supplementary Fig. 1b**) was analyzed in 145 recordings from 92 mice. All other analyses used the 137 of these recordings, from 89 mice, that contained analyzable cycles (6 to 32 mice per laboratory).

### Sleep scoring and cycle definition

All hypnograms were aligned to a 4 s epoch grid. In the multi-laboratory cohort, a single unscorable epoch flanked on both sides by the same vigilance state was assigned to that state. A sleep cycle was defined as the interval from the end of one REM episode to the onset of the next, and a wake bout as any contiguous run of non-NREM epochs within a cycle. A cycle was analyzed if it contained at least 20 s of NREM sleep and was not interrupted by a wake bout of 2 min or longer, because such a bout is not part of a single ultradian cycle. REM episodes entered from a state other than NREM did not end an analyzed cycle (none occurred in the in-house cohort). In the multi-laboratory cohort, 51 of 7,002 REM onsets followed waking and 1,310 followed a run of unscorable epochs, nearly all of which were entered from NREM sleep (1,262); 1,295 of the onsets after unscorable epochs came from a single laboratory. In the in-house cohort, 141 cycles from 19 of the 22 mice met these criteria; in the remaining 3 mice, every cycle contained a wake bout of at least 2 min. In the multi-laboratory cohort, 4,325 cycles from 89 of the 92 mice with REM onsets met these criteria.

### Causal estimation of infraslow phase

The EEG was band-pass filtered at 10–15 Hz (sigma band), and its amplitude envelope was extracted and decimated to 10 Hz. The infraslow phase was estimated from this envelope by causal windowed harmonic regression: over a trailing 128 s window, the normalized envelope was fitted with a constant, a linear trend and a sinusoid at the best-fitting frequency between 0.01 and 0.05 Hz, and the phase was evaluated at the end of the window (0°, the envelope peak; 180°, the trough). Only envelope samples at or before each time point entered the regression, although the sigma envelope itself draws on a few seconds of signal after each time point. The first 300 s of each recording were excluded.

For comparison (**Fig. 2b,c**), the same envelope was also phased with a conventional zero-phase filter (a 0.01–0.05 Hz band-pass filter applied forward and backward, followed by the Hilbert transform) and with a future-only control estimator, a Kalman-tracked oscillator (Matsuda & Komaki, 2017; Wodeyar et al., 2021) applied to the time-reversed envelope. Phase concentration at REM onset was quantified as the resultant length of the onset phases, and its null distribution was obtained by circularly shifting each recording’s phase series relative to its own REM onsets.

### Ultradian two-process model

The NREM-to-REM transition was modeled as a discrete-time point process on the 4 s epoch grid (Truccolo et al., 2005). Every NREM epoch within an analyzed cycle constituted an epoch at risk, in which REM could begin in the following epoch. Each epoch at risk was coded as a binary observation, 1 if REM began in the next epoch and 0 otherwise, with expected value *λ*Δ*t*, where *λ* is the hazard (a rate per second built from the two processes defined below) and Δ*t* = 4 s is the epoch duration. Because *λ*Δ*t* is small, it closely approximates the probability that REM begins in the next epoch.

#### Process R

REM pressure accumulates during NREM sleep and dissipates during each REM episode:

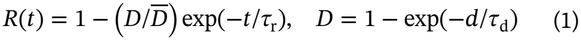

where *t* is the cumulative NREM time since the end of the preceding REM episode (held constant across wake bouts), *d* is the duration of that REM episode, *τ*_r_ is the recovery time constant of REM pressure during NREM and *τ*_d_ is the discharge time constant during REM. *D* is the pressure deficit left by the preceding REM episode (larger after longer episodes), and 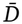 is the mean deficit over the epochs at risk used in fitting, which sets the scale of *R* without changing the fit.

#### Process I

The infraslow gate *G* is set by the past-only infraslow phase *φ*(*t*):

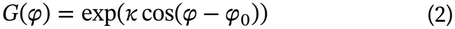

where *κ* (≥ 0) sets the modulation depth of the gate and *φ*_0_ is its preferred phase. The gate multiplies the hazard by exp(*κ*) at *φ*_0_ and by exp(−*κ*) at the opposite phase, a peak-to-trough ratio of exp(2*κ*).

#### Hazard formulation

In the two-process model (M3), the hazard is the product of a baseline rate and one multiplicative factor for each process:

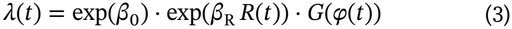

where exp(*β*_0_) is the baseline rate and *β*_R_ weights Process R. Taking logarithms turns this product into an additive log-hazard, which was fitted. Writing the gate’s exponent as *κ* cos(*φ* − *φ*_0_) = *κ*_c_ cos *φ* + *κ*_s_ sin *φ*, with *κ*_c_ = *κ* cos *φ*_0_ and *κ*_s_ = *κ* sin *φ*_0_, makes the model linear in its coefficients:

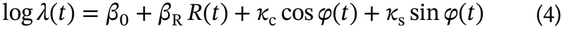

with *κ* = √(*κ*_c_^2^ + *κ*_s_^2^) and *φ*_0_ = atan2(*κ*_s_, *κ*_c_). The terms therefore combine additively on the log scale and multiplicatively on the hazard scale. M0 contains only the intercept *β*_0_, M1 adds Process R, M2 adds Process I, M3 contains both (equation 4), and M4 adds their interaction:

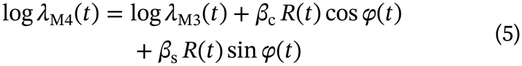

where log *λ*_M3_ is the right-hand side of equation 4 (with all coefficients refitted), and *β*_c_ and *β*_s_ are interaction weights that allow the gate’s depth and preferred phase to vary with REM pressure. The interaction is therefore not the product of the two factors, which M3 already contains, but an additional pressure-dependent term.

### Model fitting and cross-validation

Models were fitted by maximum likelihood as Poisson generalized linear models with a log link and the log of the epoch duration as an offset, with the time constants *τ*_r_ and *τ*_d_ selected by grid search. Because the discharge time constant *τ*_d_ reached the upper edge of its grid in both cohorts, it was fixed there in the models with the refractory term. Predictive performance was evaluated by leave-one-mouse-out cross-validation: each mouse was held out in turn, every model was refitted to the remaining mice (with its time constants selected again), and the held-out mouse’s log-likelihood was computed. For each model comparison, the difference in held-out log-likelihood (Δll) was computed per mouse and summed across mice. The prediction gain of one model over another is exp(Δll/*N*), where *N* is the total number of REM onsets: the geometric mean, across onsets, of the factor by which one model raises the probability of the observed onset time (×1, no gain). To evaluate how far ahead of an onset the infraslow phase carries information, the comparison of M3 with M1 was repeated with the phase evaluated 16 s or 64 s before each epoch at risk (Supplementary Table 1).

The empirical hazard (**Figs 2g,h and 3e,f**) is the number of REM onsets per hour of NREM at risk, that is, per hour of NREM time during which REM could begin (see Ultradian two-process model). It was computed in tertiles (**Figs 2g and 3e**) or quintiles (**Figs 2h and 3f**) of Process R defined with equal time at risk, and in six 60° bins of past-only phase centered on the gate’s fitted peak *φ*_0_, with the favorable half-cycle defined as within 90° of this peak. Descriptive hazard ratios are reported with 95% confidence intervals from 2,000 bootstrap resamples of mice.

### Post-wake refractory term

To capture post-wake suppression, the refractory term adds *c* exp(−*r*/*τ*_ref_) to the log hazard, where *r* is the NREM time since the end of the last wake bout, or since the end of REM before a cycle’s first wake bout. Equivalently, it multiplies the hazard by exp(*c* exp(−*r*/*τ*_ref_)), which recovers toward 1 as NREM accumulates. With this term, the full hazard of the two-process model is

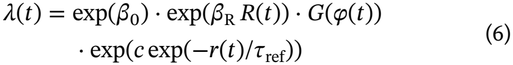

where *G* is the gate of equation 2, *c* sets the depth of the refractory period (negative when it suppresses the hazard) and *τ*_ref_ is its recovery time constant, selected from a fixed grid between 2 and 512 s. A wake bout followed REM in 94% of multi-laboratory and 99% of in-house cycles, so for more than 98% of the NREM time at risk *r* was the time since waking. The refractory term was introduced post hoc, after the five models had been compared; its form and grid were fixed in the in-house cohort before the multi-laboratory cohort was fitted. Adding it to each of M0–M4 gives five extended models, evaluated by the same cross-validation.

### Statistical analysis and reproducibility

Model comparisons were tested across mice by one-sided Wilcoxon signed-rank tests on the per-mouse differences in held-out log-likelihood. For each comparison we report the number of mice improved, the p value and the prediction gain. p values in **Figs 2e,f and 3c,d** were Holm-adjusted (Holm, 1979) across eight post hoc comparisons: each model against M0, and M3 and M4 against M1 and M2. p values for the refractory term (**Fig. 4d** and **Supplementary Fig. 2c**) were Holm-adjusted across six post hoc comparisons: the term added to each of M0–M4, and both processes added to the term alone. In **Fig. 4e**, the comparisons of M3 with M1 and M2, each with the refractory term, were Holm-adjusted across these two; their in-house counterparts (**Supplementary Fig. 2d**) are unadjusted. Equivalence of M3 and M4 was assessed by two one-sided tests (TOST; Schuirmann, 1987), with an equivalence margin of one-fifth of the mean per-mouse gain per onset from M0 to M3 or, for models with the refractory term, one-fifth of the gain from the refractory term alone to M3 with it, which is narrower. Supplementary Table 1 lists every comparison with its status and correction. Medians across mice in the figures are Hodges–Lehmann estimates, and hourglass correlations are Spearman’s ρ with 95% confidence intervals from 5,000 bootstrap resamples of mice.

## Data and code availability

The multi-laboratory dataset is available from OpenNeuro (ds006366; https://openneuro.org/datasets/ds006366). The in-house EEG and EMG recordings are available from the corresponding author on request. Source data will be made available in a public repository on publication. The analysis code is available to the editors and reviewers with this submission and will be released publicly under the MIT license on publication.

## Use of AI tools

Claude (Anthropic) was used to write analysis and figure code and to draft and edit text under the authors’ direction. The authors reviewed all code, results and text and take full responsibility for the content.

## Author contributions

**SS:** Conceptualization, Data curation, Formal analysis, Funding acquisition, Investigation, Methodology, Project administration, Resources, Software, Supervision, Validation, Visualization, Writing – original draft, Writing – review & editing.

**MM:** Data curation, Investigation, Writing – review & editing.

## Supplementary information

**Supplementary Table 1.** Summary of model comparisons and statistical tests.

| **Cohort** | **Comparison** | **Mice improved** | **p** | **Gain** | **Status** |
|---|---|---|---|---|---|
| In-house | M1 against M0 | 15 of 19 | 0.032 (Holm, 8) | 1.21 | Post hoc |
| In-house | M2 against M0 | 14 of 19 | 0.032 (Holm, 8) | 1.21 | Post hoc |
| In-house | M3 against M0 | 15 of 19 | 0.029 (Holm, 8) | 1.45 | Post hoc |
| In-house | M4 against M0 | 15 of 19 | 0.025 (Holm, 8) | 1.44 | Post hoc |
| In-house | M4 against M1 | 14 of 19 | 0.032 (Holm, 8) | 1.19 | Post hoc |
| In-house | M4 against M2 | 16 of 19 | 0.032 (Holm, 8) | 1.20 | Post hoc |
| In-house | Process R added to Process I (M3 vs M2) | 16 of 19 | 0.032 (Holm, 8) | 1.20 | Post hoc |
| In-house | Process I added to Process R (M3 vs M1) | 14 of 19 | 0.032 (Holm, 8) | 1.20 | Post hoc |
| In-house | Process I added to Process R, phase read 16 s earlier | 14 of 19 | 0.001 | 1.16 | Post hoc |
| In-house | Process I added to Process R, phase read 64 s earlier | 12 of 19 | 0.524 | 1.00 | Post hoc |
| In-house | Interaction added (M4 vs M3) | 11 of 19 | 0.445 | 0.99 | Post hoc |
| In-house | Refractory term added to each of M0–M4 | 17–18 of 19 | ≤ 5e-4 (Holm, 6) | 1.34–1.71 | Post hoc |
| In-house | Refractory term added to M3 | 18 of 19 | 2e-4 (Holm, 6) | 1.36 | Post hoc |
| In-house | Process I added, with the refractory term | 13 of 19 | 0.020 | 1.06 | Post hoc |
| In-house | Process R added, with the refractory term | 13 of 19 | 0.084 | 1.10 | Post hoc |
| In-house | Both processes added to the refractory term | 12 of 19 | 0.072 (Holm, 6) | 1.16 | Post hoc |
| In-house | Interaction added, with the refractory term | 7 of 19 | 0.909 | 0.98 | Post hoc |
| Multi-laboratory | M1 against M0 | 80 of 89 | 2e-12 (Holm, 8) | 1.28 | Post hoc |
| Multi-laboratory | M2 against M0 | 64 of 89 | 6e-5 (Holm, 8) | 1.04 | Post hoc |
| Multi-laboratory | M3 against M0 | 80 of 89 | 2e-12 (Holm, 8) | 1.33 | Post hoc |
| Multi-laboratory | M4 against M0 | 80 of 89 | 2e-12 (Holm, 8) | 1.33 | Post hoc |
| Multi-laboratory | M4 against M1 | 63 of 89 | 6e-5 (Holm, 8) | 1.04 | Post hoc |
| Multi-laboratory | M4 against M2 | 80 of 89 | 2e-12 (Holm, 8) | 1.27 | Post hoc |
| Multi-laboratory | Process R added to Process I (M3 vs M2) | 81 of 89 | 2e-12 (Holm, 8) | 1.28 | Planned |
| Multi-laboratory | Process I added to Process R (M3 vs M1) | 63 of 89 | 6e-5 (Holm, 8) | 1.04 | Planned |
| Multi-laboratory | Process I added to Process R, phase read 16 s earlier | 58 of 89 | 4e-4 | 1.01 | Post hoc |
| Multi-laboratory | Process I added to Process R, phase read 64 s earlier | 44 of 89 | 0.668 | 1.00 | Post hoc |
| Multi-laboratory | Interaction added (M4 vs M3) | 44 of 89 | 0.540 | 1.00 | Post hoc |
| Multi-laboratory | Refractory term added to each of M0–M4 | 74–78 of 89 | ≤ 5e-12 (Holm, 6) | 1.16–1.23 | Post hoc |
| Multi-laboratory | Refractory term added to M3 | 76 of 89 | 5e-12 (Holm, 6) | 1.17 | Post hoc |
| Multi-laboratory | Process I added, with the refractory term | 62 of 89 | 8e-5 (Holm, 2) | 1.02 | Planned, not blind |
| Multi-laboratory | Process R added, with the refractory term | 81 of 89 | 2e-12 (Holm, 2) | 1.24 | Planned, not blind |
| Multi-laboratory | Both processes added to the refractory term | 80 of 89 | 5e-12 (Holm, 6) | 1.26 | Post hoc |
| Multi-laboratory | Interaction added, with the refractory term | 38 of 89 | 0.992 | 1.00 | Planned (equivalence), not blind |

Mice improved: number of mice in which the more complex model had the higher held-out log-likelihood. p: one-sided Wilcoxon signed-rank test across mice on the per-mouse difference in held-out log-likelihood; unadjusted unless marked “Holm, 8” (adjusted across eight comparisons within each cohort: each model against M0, and M3 and M4 against M1 and M2), “Holm, 6” (across the six post hoc comparisons involving the refractory term: adding it to each of M0–M4, and adding both processes to the refractory term alone) or “Holm, 2” (across the two planned tests with the refractory term). Gain: exp(Δ log-likelihood per onset), the geometric mean factor by which the more complex model raises the probability of each observed REM onset time; a range is given where a row covers five models.
All in-house tests are post hoc. In the multi-laboratory cohort, the two tests of one process added to the other (M3 vs M1 and M3 vs M2) were specified in an analysis plan before the models were fitted to this cohort; their p values are Holm-adjusted with the other six comparisons, as in Fig. 3d. The refractory term was introduced after the models without it had been compared; the multi-laboratory tests with it marked planned were planned after the in-house results were known and are therefore not blind. The interaction rows test for improvement; equivalence to no interaction was tested separately by two one-sided tests. The equivalence margins were one-fifth of the mean per-mouse gain per onset from M0 to M3 (±0.056 in-house and ±0.039 multi-laboratory) or, with the refractory term, one-fifth of the gain from the refractory term alone to M3 with it (±0.007 and ±0.027). These tests gave p = 0.011 (equivalent) without and p = 0.631 (equivalence not shown) with the refractory term in the in-house cohort, and p = 1e-16 and p = 1e-14 (both equivalent) in the multi-laboratory cohort.

**Supplementary Fig. 1.**
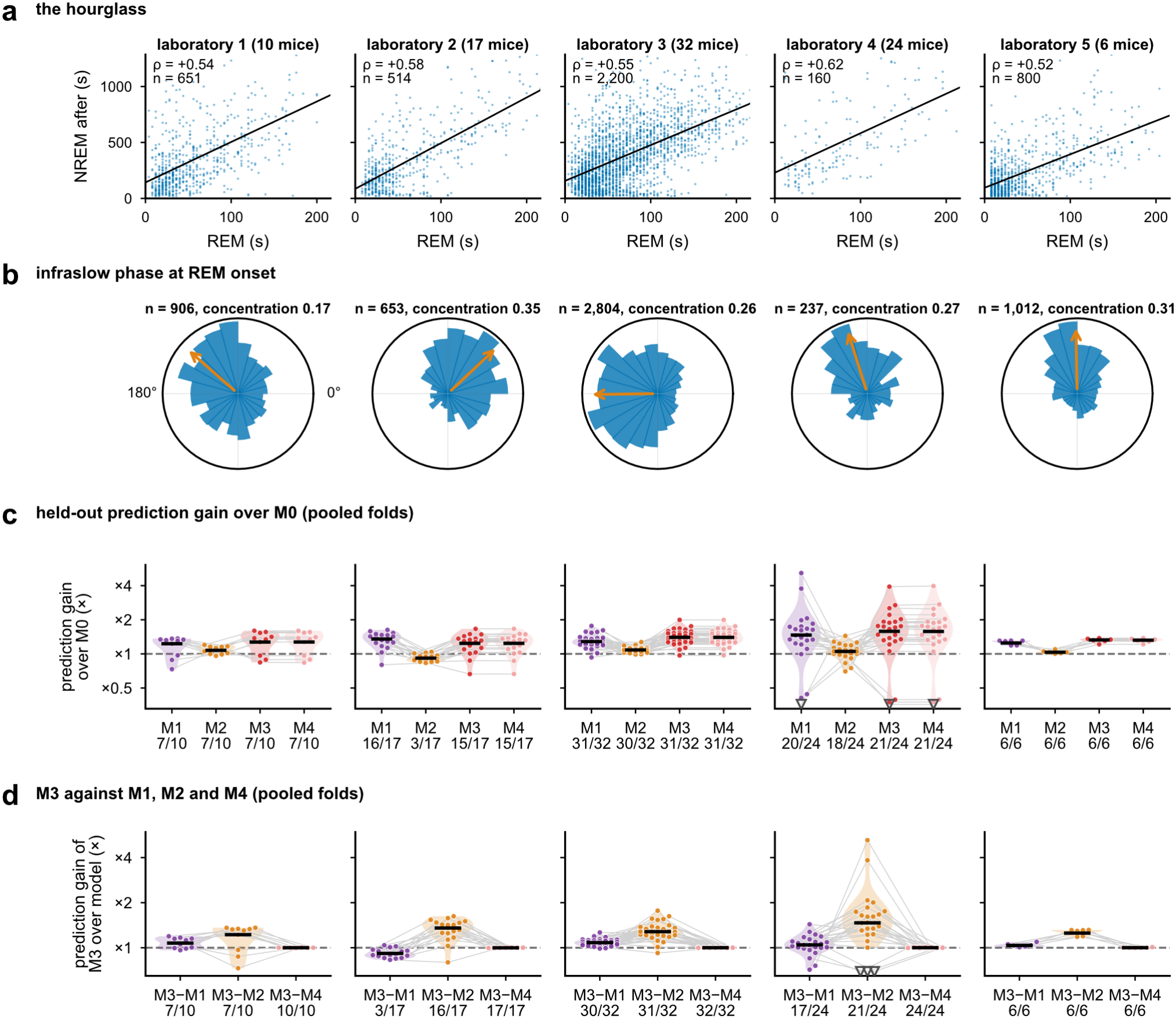
Laboratory-by-laboratory breakdown of the multi-laboratory cohort. Columns correspond to individual laboratories (10, 17, 32, 24 and 6 mice); panels follow the layout of Fig. 3a–d, with a shared y axis across each row. **a**, REM episode duration against subsequent NREM duration (ρ, Spearman’s rank correlation; line, least-squares fit). **b**, Past-only infraslow phase at every REM onset entered from NREM sleep after the first 300 s of each recording (0°, sigma-envelope peak, at right); arrow, mean phase direction. **c**, Held-out prediction gain of M1–M4 over M0, one dot per mouse, from the pooled leave-one-mouse-out folds of Fig. 3c; numbers indicate mice improved. **d**, Prediction gain of M3 over M1, M2 and M4 (as in Fig. 3d); for M4, the number indicates mice within the equivalence margin.

**Supplementary Fig. 2.**
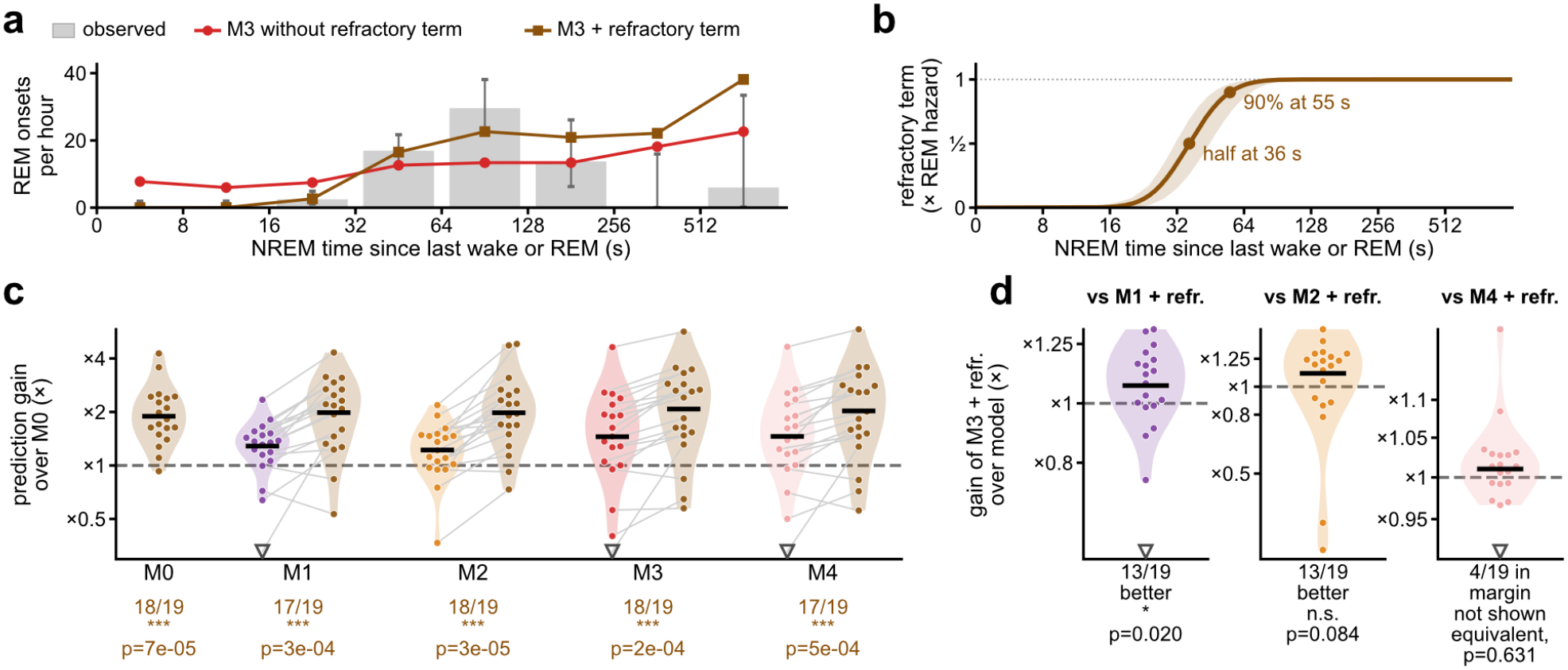
The post-wake refractory period in the in-house cohort. Data from 19 head-fixed mice and 141 analyzed cycles; panels a–d follow the layout of Fig. 4b–e. **a**, Empirical REM onsets per hour of NREM at risk against NREM time since the last wake bout or REM episode (bars, exact Poisson 95% confidence intervals), with M3 predictions without (red) and with (brown) the refractory term; no analyzed onset occurred within the first 16 s. **b**, Fitted refractory term with its 95% bootstrap confidence band across mice; its depth in the first 16 s is not estimated, only its recovery. **c**, Held-out prediction gain over M0 per mouse for M0–M4 without and with (brown) the refractory term; values below each model give the mice improved by the term and p, Holm-adjusted across six comparisons. **d**, Prediction gain of M3 with the refractory term over M1, M2 and M4, each including the refractory term and plotted on its own y-axis scale (unadjusted p); for the interaction, the number indicates mice within the equivalence margin (one-fifth of the gain from the refractory term alone to M3 with it, much narrower than in Fig. 2f; equivalence not shown, p = 0.631). With the refractory term included, the gate still contributed (13 of 19 mice, p = 0.020, unadjusted), whereas pressure did not (p = 0.084), and M3 with the term did not significantly outperform the refractory term alone (12 of 19 mice, Holm-adjusted p = 0.072). Statistics: one-sided Wilcoxon signed-rank tests on per-mouse totals (*p < 0.05; ***p < 0.001; n.s., not significant); all tests are post hoc; horizontal bars, Hodges–Lehmann medians; open triangles, mice off scale.

